# A Hedgehog-FoxF1;FoxF2 Signaling Pathway Controls Genesis of Murine Congenital Ureteropelvic Junction Obstruction

**DOI:** 10.64898/2026.12.07.771905

**Authors:** Jon L. Lacanlale, Sara Qubisi, Norman D. Rosenblum

## Abstract

**Introduction:** Ureteropelvic Junction Obstruction (UPJO), defined by intrinsic mural narrowing at the pelvic-ureteric junction (UPJ), is the most common cause of congenital urinary tract obstruction. Despite its propensity to cause chronic kidney disease, the pathogenesis of UPJO is largely undefined and no biomarkers or specific medical therapies exist. Previously, we showed that constitutive active Hedgehog signaling, generated via deletion of the murine *Ptch1* receptor in *Osr1+* metanephric progenitors (*Ptch1*-KO), causes UPJO due to the formation of an ectopic cluster of Hh active, *Raldh2+* stromal cells, mislocalized to the UPJ. This same molecular signature is shared with UPJ tissue isolated from a subset of children with UPJO (Sheybani-Deloui, S et al. J Am Soc Nephrol (2018) 29: 532-544. PMID: 29109083). The molecular effectors that act downstream of Hedgehog signaling during the genesis of UPJO are undefined.

**Methods:** Bulk and single cell RNA-sequencing of *Ptch1*-KO kidney tissue was used to determine downstream effectors of constitutive Hh signaling. Tissue clearing and lightsheet fluorescence microscopy were used to generate three-dimensional reconstruction of ureteropelvic junctions.

**Results:** Bulk RNA-sequencing of *Ptch1*-KO kidney tissue identified de novo expression of *FoxF1* and *FoxF2*. In situ immunofluorescence analysis demonstrated that *FoxF1* and *FoxF2* are not normally expressed in developing kidneys but display co-expression with ectopic Raldh2+ stromal cells in *Ptch1*-KO kidney tissue. Single-cell RNA-sequencing revealed a novel mutant-specific cell cluster of *Foxd1+/Raldh2+* cortical and medullary embryonic kidney stromal cells characterized by specific expression of *FoxF1* and *FoxF2* in *Ptch1*-KO mice. Genetic inactivation of either *FoxF1* or *FoxF2* in *Ptch1*-KO mice completely rescued UPJO and hydronephrosis.

**Conclusion:** A novel Hh-dependent FoxF1/FoxF2 pathogenic pathway is sufficient to generate a novel ectopic cluster of embryonic kidney stromal cells that cause UPJO. These results provide a basis for development of novel diagnostic and therapeutic targets.

## Introduction

Congenital Anomalies of the Kidney and Urinary Tract (CAKUT) represent a spectrum of developmental disorders,^1–4^ which account for 20-30% of all congenital anomalies and are the leading cause of childhood chronic kidney disease.^5–12^ Congenital Ureteropelvic Junction Obstruction (UPJO), the most common obstructive CAKUT phenotype with an incidence of 1:1000 liveborns and a wide spectrum of severity, is defined by impaired urine outflow due to an occlusion at the region connecting the kidney pelvis and ureter, known as the ureteropelvic junction.^13–16^ Histopathologic analysis of obstructive tissue obtained from pediatric patients with UPJO at the time of surgical correction or necropsy demonstrated narrowing of the ureter at the UPJ, deposition of extracellular matrix, infiltration of inflammatory cells, smooth muscle hypertrophy, and in some cases changes to the renal parenchyma.^17–21^ While 50-70% of UPJO cases resolve or do not progress to a degree of obstruction requiring surgical intervention, clinical tools to effectively determine its natural history including which patients will require surgical intervention are lacking. This gap in knowledge is due, in large part, to a lack of understanding of molecular mechanisms that control formation of the normal and obstructed UPJ.

Constitutive activation of Hedgehog (Hh) signaling during early stages of murine kidney development results in UPJO and obstructive hydronephrosis.^22^ Mammalian canonical Hh signaling is initiated when Hh ligand binds and inactivates the transmembrane protein receptor Patched1 (PTCH1). Degradation of PTCH1 results in accumulation of Smoothened (SMO), an intracellular receptor, at the primary cilium and activation of downstream cascades resulting in the processing and translocation of GLI transcription factors into the nucleus.^23–24^ In the absence of Hh ligand, PTCH1 constitutively binds and inhibits SMO activity. In contrast, deficiency or inactivity of PTCH1 causes constitutive SMO activity and constitutive active Hh signaling activity. Our previously published work demonstrated that constitutive activation of Hedgehog (Hh) signaling targeted to the *Osr1+* metanephric mesenchyme via genetic inactivation of *Patched 1* (*Ptch1*), results in UPJO and obstructive hydronephrosis in mice.^22^ *Ptch1* deficiency resulted in ectopic localization of a subset of stromal cells marked by cortical stroma markers *Foxd1* and *Raldh2*, to the ureteropelvic junction, presumably obstructing this region. Analysis of obstructive tissue resected from pediatric patients with UPJO collected during pyeloplasty demonstrated upregulation of Hh signaling components, *Ptch2*, *Gli1*, and *Hhip* as well as the stromal marker *Foxd*.^22^ However, the molecular mechanisms downstream of Hh signaling involved in the development of UPJO are yet undefined.

Here, we show that *FoxF1* and *FoxF2* act downstream of Hh signaling to cause UPJO. Bulk RNA-sequencing of mouse embryonic kidneys with spatiotemporal deletion of *Ptch1* in the *Osr1+* metanephric mesenchyme (*Ptch1*-KO) revealed upregulation of *FoxF1* and *FoxF2*. Immunofluorescence analysis confirmed ectopic localization of *FoxF1* and *FoxF2* in *Ptch1*-KO kidneys and co-expression with ectopic Raldh2+ stromal cells. Single-cell RNA-sequencing (scRNA-seq) identified a novel cell cluster specific to *Ptch1*-KO kidneys, of cortical and medullary stroma identity, and unique for expression of both *FoxF1* and *FoxF2*. Three-dimensional tissue reconstruction established that the *Ptch1*-KO UPJ is obstructed by ectopically localized Raldh2+ stromal cells. Genetic inactivation of *FoxF1* or *FoxF2* in the *Ptch1*-KO background rescued the UPJO phenotype; 3D-reconstruction confirmed the absence of obstructive Raldh2+ stromal cells at the UPJ of *Ptch1*;*FoxF1*-KO and *Ptch1*;*FoxF2*-KO kidneys. Together, these findings indicate that Hh-FoxF1/FoxF2 signalling controls localization of ectopic stromal cells to the UPJ and causes UPJO with obstructive hydronephrosis.

## Methods

### Mouse Models

Mice were housed at The Centre for Phenogenomics (TCP) (Toronto, Canada). All experimental protocols were approved by the TCP Animal Ethics Committee and were performed in accordance with the regulations of the Canadian Council on Animal Care (CCAC). *Osr1^eGFPCreErt2^* (*Osr1Cre*) mice were bred with *Ptch1^+/-^* mice to generate *Osr1Cre;Ptch1^+/-^* mice.^25,26^ *Ptch1^loxP/loxP^* mice were mated with *Rosa26-tdTomato* mice (*Gt(ROSA)26Sor^tm9(CAG-tdTomato)Hze/J^*^)^ (Jackson Laboratories) to generate *Ptch1^loxP/loxP^;R26^Td/Td^* mice.^27^ *Osr1Cre;Ptch1^+/-^* males were bred with *Ptch1^loxP/loxP^* and *Ptch1^loxP/loxP^;R26^Td/Td^* females to generate *Osr1Cre;Ptch1^loxP/-^* mutants and *Ptch1^loxP/+^* controls as well as *Osr1Cre;Ptch1^loxP/-^;R26^Td/+^* mutants and *Osr1Cre;Ptch1^loxP/+^;R26^Td/+^* controls, respectively. *FoxF1^loxP/loxP^* mice (provided by V. Kalinichenko, University of Arizona, Phoenix, USA) were mated with NLS-Cre mice to generate *FoxF1^+/-^* mice.^28,29^ *Osr1Cre* mice were mated with *FoxF1*^+/-^ mice to generate *Osr1Cre;FoxF1*^+/-^ mice. *Osr1Cre;FoxF1*^+/-^ males were bred with *FoxF1^loxP/loxP^* females to generate *Osr1Cre;FoxF1^loxP/-^* mutants and *FoxF1^loxP/+^* controls*. Osr1Cre;Ptch1*^+/-^ mice were bred with *FoxF1^+/-^* mice to generate *Osr1Cre;Ptch1*^+/-^;*FoxF1^+/-^* males. *Ptch1^loxP/loxP^* mice were bred with *FoxF1^loxP/loxP^* mice to generate *Ptch1^loxP/+^;FoxF1^loxP/+^* mice that were intercrossed to generate *Ptch1^loxP/loxP^;FoxF1^loxP/loxP^* mice. *Osr1Cre;Ptch1*^+/-^; *FoxF1^+/-^* males were bred with *Ptch1^loxP/loxP^;FoxF1^loxP/loxP^* to generate *Osr1Cre;Ptch1^loxP/-^;FoxF1^loxP/-^* mutants and *Ptch1^loxP/+^;FoxF1^loxP/+^* controls. *Osr1Cre;Ptch1*^+/-^ mice were bred with *FoxF2^+/-^* mice to generate *Osr1Cre;Ptch1*^+/-^;*FoxF2^+/-^* males. *Ptch1^loxP/loxP^* mice were bred with *FoxF2^loxP/loxP^* mice (provided by W. Ono, University of Texas Health Science Center, Texas, USA) to generate *Ptch1^loxP/+^;FoxF2^loxP/+^* mice that were intercrossed to generate *Ptch1^loxP/loxP^;FoxF2^loxP/loxP^* mice.^30^ *Osr1Cre;Ptch1*^+/-^; *FoxF2^+/-^* males were bred with *Ptch1^loxP/loxP^;FoxF2^loxP/loxP^* to generate *Osr1Cre;Ptch1^loxP/-^;FoxF2^loxP/-^* compound mutants and *Ptch1^loxP/+^;FoxF2^loxP/+^* controls. The morning of vaginal plug was designated as embryonic day (E) 0.5. Cre recombinase activity in embryos expressing *ERT2* was induced via intraperitoneal injection of pregnant females with 3mg of Tamoxifen (Sigma) dissolved in Sesame oil (Sigma) at E9.5. Age-matched littermate controls were used.

### Light-Sheet Fluorescence Imaging and Reconstruction

Micro-dissected regions containing the UPJ were generated at E18.5 and fixed in 4% PFA:PBS at 4°C overnight. Samples were washed and incubated in UbasM40, which contains 25% Urea (Sigma), 40% Meglumine (Sigma), and 1% Triton X-100 (Sigma), with vigorous agitation for 5 days at room temperature. Once optically clear, the samples were washed and incubated in 0.01% PBST, which contains 0.01% Triton X-100 in 1X PBS (Wisent), for 2 hours at room temperature. Samples were incubated in serum-free protein block DAKO (Agilent Technologies) for 2 hours at room temperature and subsequently incubated in primary antibodies diluted in blocking solution at 4°C overnight. The samples were then incubated with secondary antibodies diluted in blocking solution and DAPI at 4°C overnight. The micro-dissected regions were washed and incubated in UbasM2, which contains 25% Urea (Sigma) and 40% Sucrose (Sigma), with vigorous agitation for 5 days at room temperature. The samples were mounted in 1.5% Ultrapure™ Low Melting Point Agarose (Thermofisher) dissolved in UbasM2. Imaging was performed using ZEN imaging software (Zeiss) and a Zeiss Light Sheet Z1 light sheet microscope at the Imaging Facility in the SickKids Research Institute. 3D reconstruction and videos of the UPJ regions were generated using the Arivis 4D platform (Zeiss).

### Fluorescence-Activated Cell Sorting (FACS)

For gene expression analysis of *Osr1*^+^ cells and their descendant kidneys were collected at E18.5 and processed individually. Single cell suspensions were generated by placing each kidney pair into 500 uL of 3mg/mL collagenase B (Sigma-Aldrich) in Accumax (Cedarlane) and incubated at 37°C with trituration. The cells were centrifuged at 4,000 RPM at 4°C for 5 minutes and the supernatant was discarded. The pellet was re-suspended in sorting buffer containing 0.5M EDTA and 1% fetal bovine serum (FBS) and subsequently centrifuged at 4,000 RPM at 4°C for 5 minutes and the supernatant was discarded. Cells from each sample were filtered through a 70 µm cell strainer (Sarstedt) into a polypropylene round bottom tube (Falcon). DAPI was added at a concentration of 0.5mg/mL to label dead cells. Cells were isolated using the Sony MA900 (Sony Biotechnology) cell sorter at the Flow Cytometry Facility located in the SickKids Research Institute. Tdtomato+ (*Osr1+* cells and descendants) and TdTomato- (*Osr1-* cells) cells were collected in 350uL of lysis buffer, Buffer RLT (Qiagen), and stored at -80°C.

### Immunofluorescent staining of tissue

Immunostaining was performed on paraffin-embedded, PFA-fixed mouse embryonic kidney sections (5 μm). Sections were deparaffinized in xylene, rehydrated through graded ethanol, and subjected to antigen retrieval in sodium citrate buffer (pH 6.0) using a microwave pressure cooker. Sections were blocked in DAKO Protein Block Serum-Free (Agilent Technologies) followed by primary antibodies against FoxF1 (R&D Systems, Catalog # AF4798) or FoxF2 (R&D Systems, Catalog # AF6988) and ALDH1A2 (RALDH2) (Abcam, Catalog #ab96060) overnight at 4 °C, followed by PBS washes and incubation with secondary antibodies. Slides were mounted with DAKO Fluorescence Mounting Medium (Agilent Technologies) and imaged using Zeiss epifluorescence microscope. For each kidney, a minimum of three sections from at least three biological replicates were analyzed.

### RNA Isolation and Quantitative Real-Time PCR

RNA was isolated from sorted *Osr1+* derived cells (TdTomato+ population) and non-*Osr1*+ cells (TdTomato- population) in control and *Ptch1*-KO as per the RNeasy® Micro-kit protocol (Qiagen). First strand cDNA Synthesis (Invitrogen) was used to generate cDNA from extracted RNA using oligo-dT primers and superscript (II) (Invitrogen). Real-time PCR reaction mix contained 1ng of cDNA, SYBR green master mix (Invitrogen) and primers to a total volume of 10µl. Quantitative real-time PCR (qRT PCR) amplification was conducted using the Applied Biosystems ViiA 7 Real-Time PCR System. Relative levels of mRNA expression were determined using the DDCT method where each value was normalized to *ß*-2 *microglobulin* (*B2M*) or *Gapdh* expression.

### Bulk RNA-sequencing

Whole kidney RNA-seq was performed using E18.5 kidneys stored in RNAlater (Sigma) at - 20°C. RNA quality was determined using the RNA 6000 Pico LabChip (Agilent). RNA-sequencing was conducted by The Centre for Applied Genomics (TCAG) at the SickKids Research institute on the NovaSeq SP flowcell system. The quality of the sequencing data was assessed using FastQC and adaptors were trimmed using Trim Galore. Raw trimmed reads were aligned to the genome reference sequence, GRCm39, M29 Gencode gene models using the STAR aligner. Filtered star alignments were processed to extract raw read counts for genes using htseq-count. MultiQC was used to generate a consolidated report from FastQC screening of both trimmed and untrimmed reads, and from START and htseq-count results. Differential gene expression analysis was performed with DeSeq2 and EdgeR. Data are deposited in the NCBI Gene Expression Omnibus databank with GEO accession number GSE349660.

### Single-cell RNA Sequencing and Data Analysis

For single-cell RNA Sequencing (scRNA-seq), the region of the kidney containing the UPJ was micro-dissected, flash frozen in liquid nitrogen, and stored at -80°C. Sample processing and RNA-seq were performed at the Princess Margaret Genomic Centre (PMGC) (Toronto). Single cell suspensions were generated for scRNA-seq as described by the Chromium Fixed RNA Profiling Reagent Kit and Single Cell Gene Expression Flex Fixed RNA Profiling workflow (10x Genomics). Raw FASTQ reads were aligned to the mm10 genome, and a probe set was generated for the tdTomato reporter. Cell Ranger (10x Genomics) was used to convert gene-barcode matrices as recommended by the manufacturer. The raw matrices were processed using the standard Seurat v5.0 workflow.^31^ Cells with a mitochondrial gene percentage of greater than 8% and library size below 10,000 genes per cells were filtered out. DoubletFinder was used to filter out cell doublets.^32^ Blood cells, platelets, and macrophages were omitted. Analysis was conducted on 32,528 control and 33,016 *Ptch1*-KO cells. A global-scaling normalization method and a linear transformation was performed to normalize and scale the remaining data, respectively. Principal component analysis (PCA) was conducted on the top 2,000 variable genes. FindNeighbors and FindClusters functions were used to cluster cells, a resolution of 1 was used and the principal component used was selected as determined by the point in which an individual component captures less 5% of standard deviation and the components cumulatively capture 90% of the standard deviation or the point where variation changes between consecutive components by less than 0.1%, whichever of the latter two is less. Uniform Manifold Approximation and Projection (UMAP) and t-distributed Stochastic Neighbor Embedding (t-SNE) were used to project the data in a 2-dimensional manner. Differentially expressed genes (DEGs) between control and *Ptch1*-KO were identified using the FindAllMarkers function. Cluster annotation was conducted by using the FindConservedMarkers function and comparing the output to publicly available E18.5 kidney scRNA-seq data.^33,34^ The FeaturePlot function was used to determine what cell cluster express robust kidney development genes. The overall stromal population was subset and re-clustered. The standard workflow was followed to analyze these cells. Data are deposited in the NCBI Gene Expression Omnibus databank with GEO accession number GSE352084.

### Statistical Analyses

Statistical analyses were performed using GraphPad Prism software. Student’s *t*-test (two-tailed) was used to measure the difference between mean values in groups. A probability (*p*) value of ≤0.05 was considered statistically significant and error bars denote standard error of the mean (S.E.M). For multiple comparison analyses, a Bonferroni correction was used.

## Results

### FoxF1 and FoxF2 are downstream effectors of Hh signaling during UPJO pathogenesis

We previously demonstrated that constitutive activation of Hedgehog (Hh) signaling, via deletion of *Ptch1* in murine *Osr1+* renal progenitors, results in congenital obstruction of the UPJ by an ectopic population of *Foxd1*+; *Raldh2+; Ptch2+* stromal progenitor cells.^22^ Since the location of the embryonic *Foxd1+* cells that arise from *Osr1+* progenitors is normally restricted to the kidney cortex and, subsequently, the renal medulla, we hypothesize that factors upregulated by increased Hh signaling at this early stage of kidney development mediate the ectopic location of *Foxd1+* stromal cells at the UPJ resulting in UPJO. We identified Hh-dependent effectors via transcriptional analysis in *Osr1Cre;Ptch1^loxP/-^* mice (referred to here as *Ptch1*-KO) at E18.5, a stage at hydronephrosis is established, allowing for certain identification of the mutant UPJO phenotype (**Figure 1A)**. The efficiency of cre-mediated excision was confirmed by qPCR-mediated measurement of mRNA encoding *Ptch1* exon 3, the exon targeted. In *Ptch1*-KO mice, *Ptch1* exon 3 mRNA was decreased by 70% in whole E18.5 kidney tissue (p<0.0001) and in fluorescence activated cell-sorted (FACS) tdTomato+ cells (p<0.001), which represent *Osr1+* cells indelibly marked by the tdTomato-reporter (**Figure 1B, C**). qPCR for *Ptch1* exon 9, levels of which are increased in response to Hh signaling, confirmed constitutive activation of Hh signaling (**Figure 1B, C)**.

**Figure 1:**
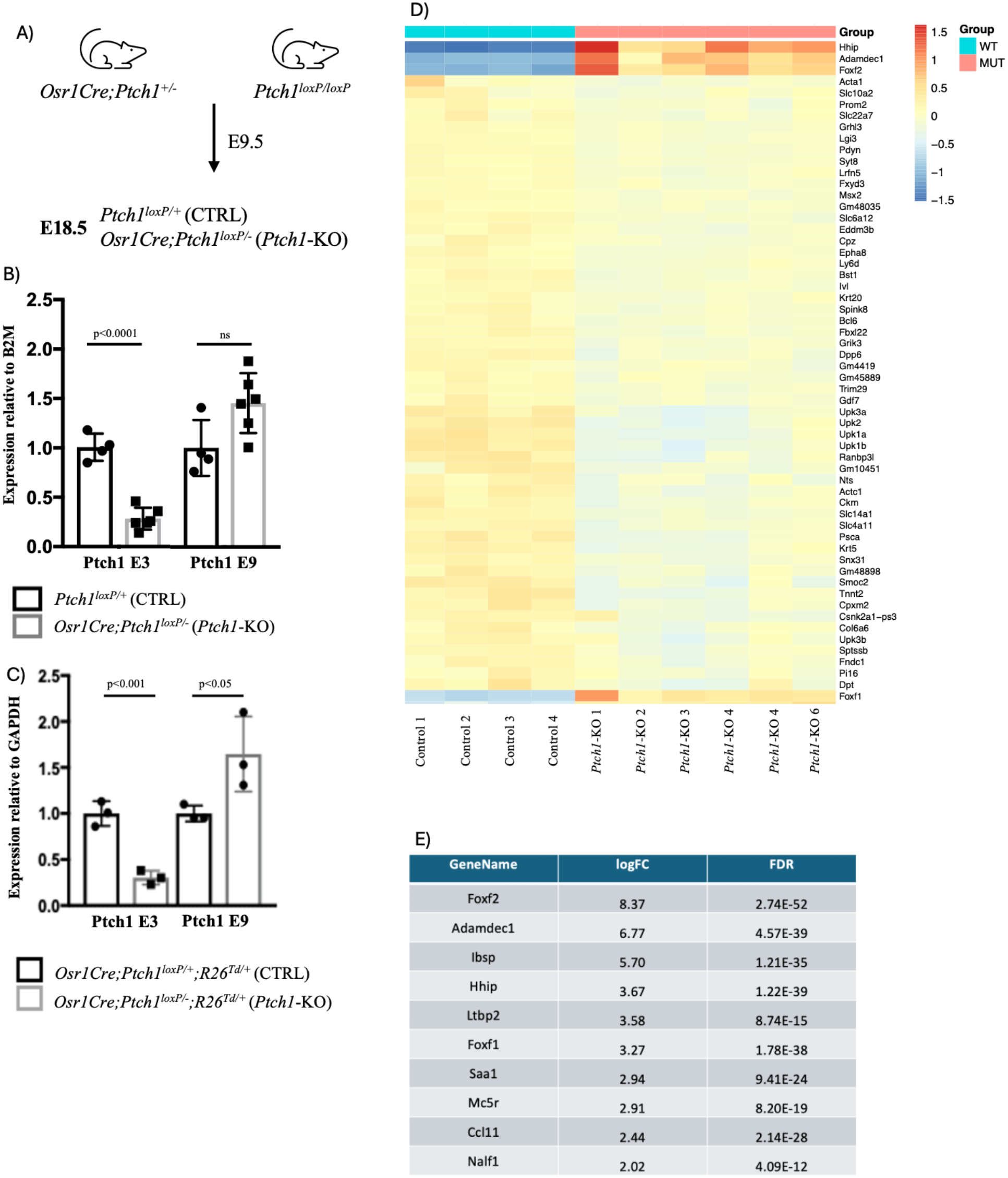
RNA-sequencing reveals FoxF1 and FoxF2 are upregulated in E18.5 *Ptch1*-KO kidneys. A) Mouse cross to generate *Ptch1-*KO mice (*Osr1Cre;Ptch1^loxP/-^*^)^. Tamoxifen was injected at E9.5 to induce cre-mediate recombination. Kidneys were collected at E18.5. B) qPCR analysis of RNA isolated from kidney tissue demonstrates that E18.5 *Ptch1*-KO kidneys exhibit a 70% reduction of *Ptch1* exon 3 (p<0.00001). Upregulation of *Ptch1* exon 9 is not statistically significant. C) qPCR analysis of fluorescence activated cell sorted (FACS) tdTomato+ cells isolated from the UPJ of E18.5 control (*Osr1Cre;Ptch1^loxP/+^;R26^Td/+^*^)^ and *Ptch1*-KO (*Osr1Cre;Ptch1^loxP/-^;R26^Td/+^*) mice. TdTomato was introduced into the *Ptch1*-KO background; tdTomato indelibly marks *Osr1*+ cells and *Osr1*-derived elements including ectopically localized Raldh2+ stromal cells. TdTomato+ cells isolated from *Ptch1*-KO UPJ exhibit a 70% reduction in *Ptch1* exon 3 (n = 3; p<0.01) and upregulation of *Ptch1* exon 9 (n = 3; p<0.05) compared to tdTomato+ cells isolated from controls. D) Heatmap of the RNA-sequencing data highlights key genes dysregulated by Hh signaling. E) The top 10 significantly upregulated genes identified *FoxF1* (FDR = 1.78E-38, logFC =3.27) and *FoxF2* (FDR = 2.74 E-52, logFC = 8.37) as targets of constitutively active Hh signaling in *Osr1*+ metanephric progenitors.

Bulk RNA sequencing, performed using E18.5 control (*Ptch1^loxP/+^*) (n = 4) and *Ptch1*-KO kidney RNA (n = 6), revealed 134 differentially expressed genes with an FDR of ≤ 0.01. Of these, 73 genes were upregulated and 61 downregulated (**Figure 1D**). We focused primarily on the upregulated genes as we hypothesized that ectopically localized Raldh2+ stromal cells represent a gain-of-function whereby they gain the capacity to migrate from the cortical stromal to the ureteropelvic junction (UPJ) of *Ptch1*-KO mice. Within the top 10 upregulated genes, we identified *FoxF1* (FDR = 1.78 E-38, logFC =3.27) and *FoxF2* (FDR = 2.74 E-52, logFC = 8.37) as potential targets of increased Hh signaling (**Figure 1E**). *FoxF1* and *FoxF2* have been previously shown to act directly downstream of Hh signaling and in cellular migration during organogenesis in nonrenal tissues.^35–42^ In these tissues, *FoxF* family members act as transcriptional activators directly downstream of Hh signaling, a function consistent with our hypothesized Hh-dependent gain-of-function.^40,43,44^

Next, we investigated the expression of FoxF1 and FoxF2 in embryonic murine kidney. FoxF1 expression was not detected in embryonic kidney tissue but was detected in the ureteric mesenchyme (**Figure 2A,A’**). Absence of FoxF1 staining using a secondary antibody only control and in mouse kidney tissue isolated from mice with genetic inactivation of *FoxF1* in *Osr1*+ metanephric progenitors (*Osr1Cre;FoxF1^loxP/-^*; referred to as *FoxF1*-KO) confirmed the specificity of the FoxF1 antibody (**Figure 2B,B’,D,D’**). Remarkably, FoxF1 was expressed de novo in kidneys of *Ptch1*-KO mice and exhibited co-expression with ectopically localized Raldh2*+* stromal cells. Unlike FoxF1, FoxF2 expression was not detected in the embryonic kidney or ureter (**Figure 2E,E’)**. Absence of FoxF2 staining using a secondary antibody only control and in mouse kidney tissue isolated from mice with genetic inactivation of *FoxF2* in *Osr1*+ metanephric progenitors (*Osr1Cre;FoxF2^loxP/-^*; referred to as *FoxF2*-KO) confirmed the specificity of the FoxF2 antibody (**Figure 2F, F’, H, H’**). Similar to FoxF1 expression, FoxF2 expression was detected in the UPJ where it exhibited co-expression with ectopic Raldh2+ stromal cells in *Ptch1*-KO kidneys (**Figure 2G, G’**). Together, these results demonstrate de novo expression of *FoxF1* and *FoxF2* in ectopic embryonic kidney stromal cells at the UPJO, consistent with a pathogenic role downstream of Hh signaling during the genesis of UPJO.

**Figure 2:**
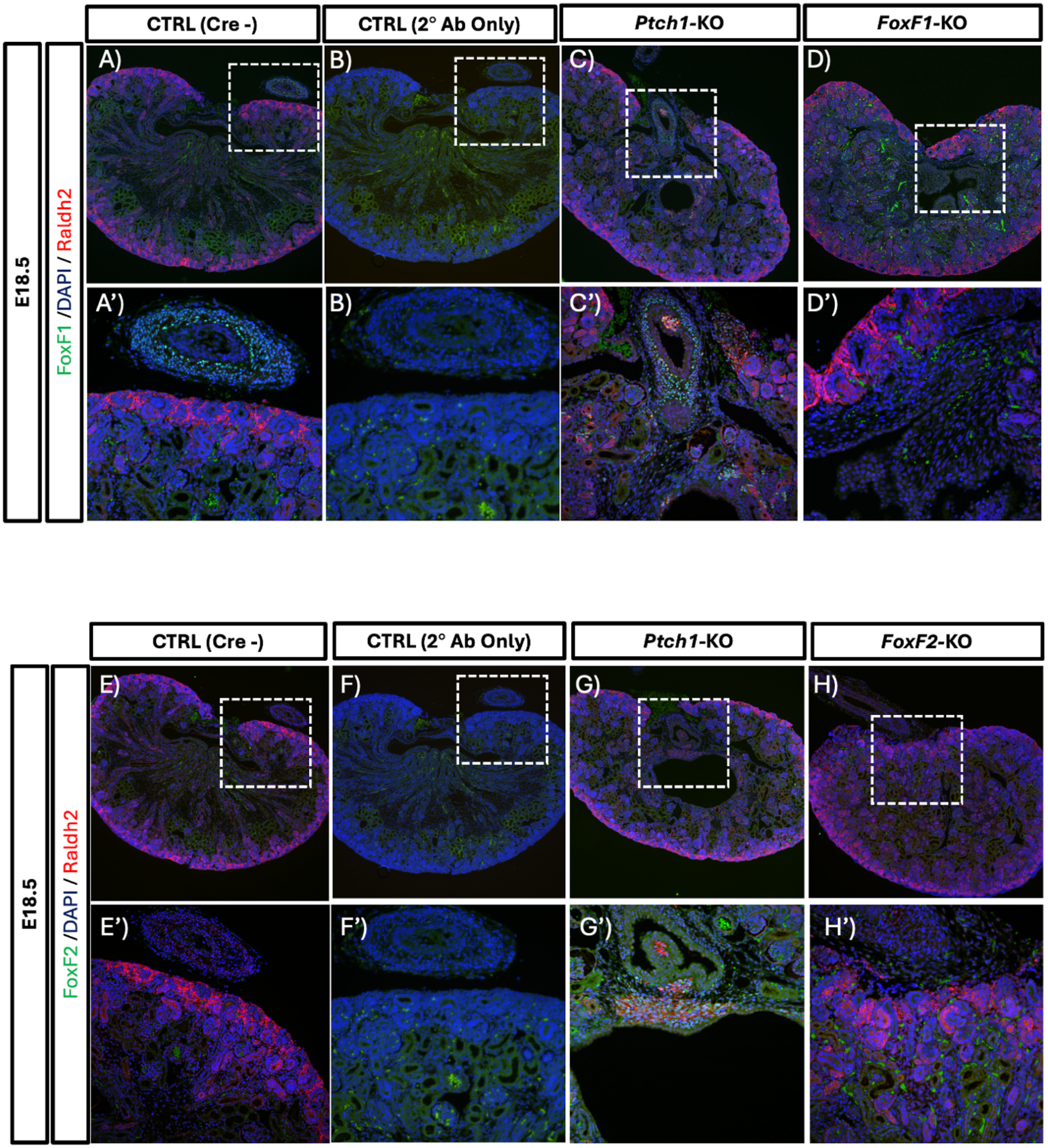
FoxF1 and FoxF2 exhibit ectopic expression in E18.5 *Ptch1*-KO kidneys and co-expression with ectopic Raldh2+ stromal cells. A, A’) FoxF1 is not normally expressed in the embryonic kidney but is expressed in the ureteric mesenchyme. B, B’) Secondary antibody-only control confirms specific expression of the FoxF1 antibody. C, C’) In *Ptch1*-KO kidneys, FoxF1 is expressed in the ureteric mesenchyme but exhibits ectopic expression in the kidney and co-expression with ectopic Raldh2+ stromal cells. D, D’) Immunostaining in *FoxF1*-KO kidneys confirms absence of FoxF1 expression in the embryonic kidney. Dotted square represents the region shown by the inset. E, E’) FoxF2 is not normally expressed in the embryonic kidney and ureteric mesenchyme. F, F’) Secondary antibody-only control confirms specific expression of the FoxF2 antibody. G, G’) In *Ptch1*-KO kidneys, FoxF2 exhibits ectopic expression in the kidney and co-expression with ectopic Raldh2+ stromal cells at the UPJ. H, H’) Immunostaining in *FoxF2*-KO kidneys confirms absence of FoxF2 expression in the embryonic kidney. Dotted square represents the region shown by the inset.

### scRNA-sequencing reveals a novel mutant-specific cluster in *Ptch1*-KO kidneys

Next, we investigated cell populations characterized by de novo expression of *Foxf1* and *Foxf2* in *Ptch1*-KO mice with UPJO. To enrich for cell populations in the region of the UPJO, we conducted scRNA-seq using a microdissected region of the kidney containing the UPJ at a stage at which UPJO is established (E18.5). Both control and *Ptch1*-KO mice used for these analyses consisted of a *tdTomato* reporter allele which indelibly labelled *Osr1*+ metanephric progenitors and their descendants and enabled identification of *Osr1+*-derived cells involved in UPJO pathogenesis. We analyzed 32,528 cells from control and 33016 cells from *Ptch1*-KO kidneys consistent with datasets previously published.^33,34^ Uniform Manifold Approximation and Projection (UMAP) visualization identified 17 cell clusters which include all the cell populations identified in the normal embryonic kidney (**Figure 3A**). Cluster identities were compared and confirmed using previous scRNA-seq datasets.^33,34^ Early progenitors were identified by nephrogenic markers, *Six2*, *Lhx1*, and *Podx1*, stromal markers, *Foxd1*, *Aldh1a2*, and *Pdgfrb*, and ureteric markers *Hoxb7*, *Gata3*, and *Wnt9b* (**Figure 3B,C,D**). Using this approach, we identified a unique mutant-specific cluster (**Figure 3A,E**) expressing *tdTomato* (**Figure 3F)** within the population of stromal cells in *Ptch1*-KO kidneys. Together, these results demonstrate a mutant-specific cell cluster of stromal identity and derived from *Osr1*+ metanephric progenitors.

**Figure 3:**
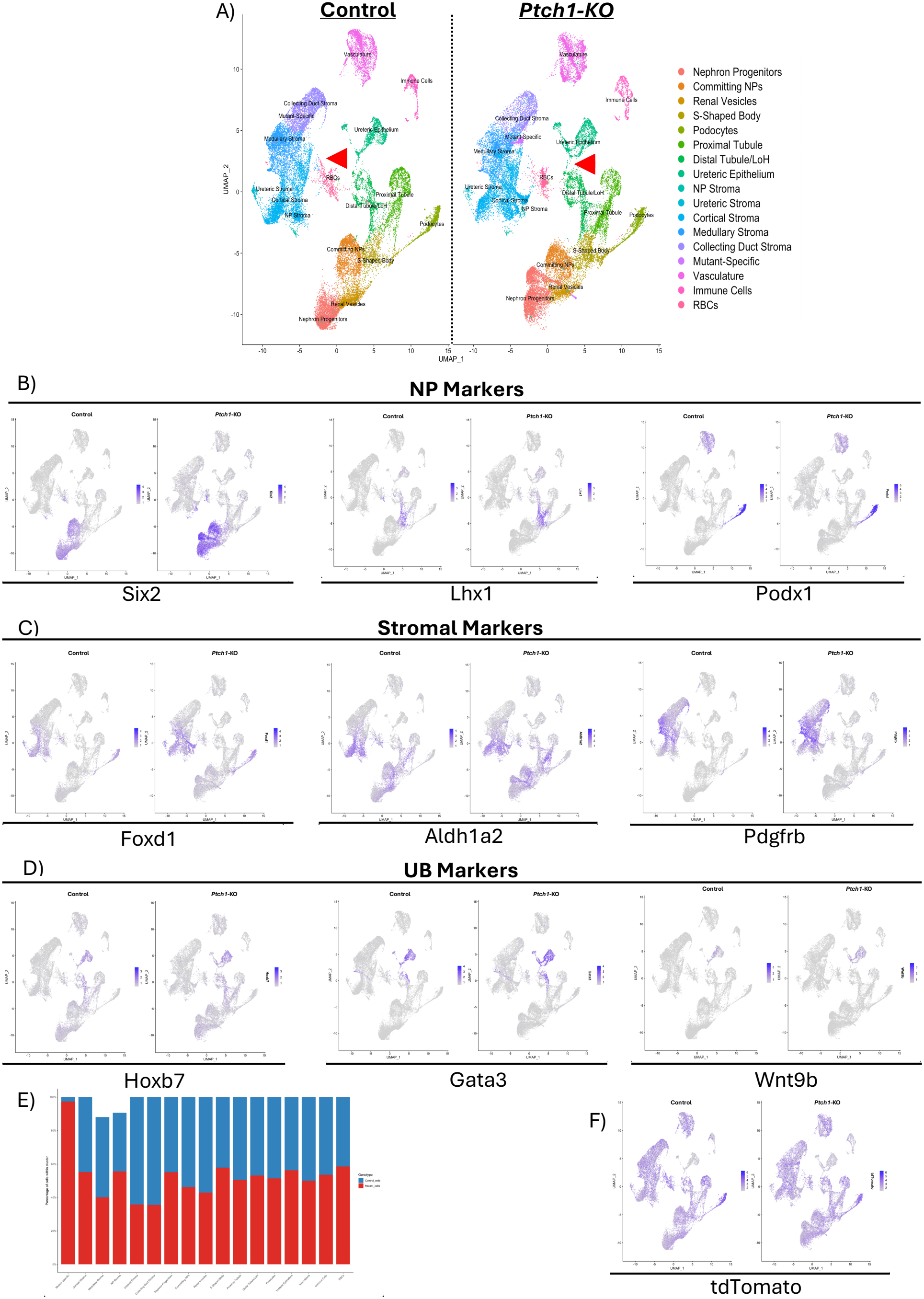
Single cell RNA-sequencing of *Ptch1*-KO kidney tissue reveals a novel mutant-specific stromal cluster. A) Uniform Manifold Approximation and Projection (UMAP) visualization of scRNA-sequencing data from E18.5 control (*Osr1Cre;R26^Td/+^*) and *Ptch1*-KO (*Osr1Cre;Ptch1^loxP/-^;R26^Td/+^*) UPJ. 17 clusters were identified which consist of all cell lineages normally present during kidney development including nephron progenitors, committed nephron progenitors, renal vesicles, s-shaped bodies, podocytes, proximal tubules, distal tubules, ureteric epithelium, nephron progenitor stroma, ureteric stroma, cortical stroma, medullary stroma, collecting duct stroma, vasculature, immune cells, and red-blood cells. *Ptch1*-KO kidneys contain a mutant-specific stromal cluster (red arrowhead). B, C, D) Representative genes used to identify the nephron, stromal, and ureteric bud progenitor clusters. E) Cell quantification reveals a novel cell cluster specific to *Ptch1*-KO kidneys. F) FeaturePlot visualization demonstrates tdTomato expression by Osr1-derived cells, including the mutant-specific cluster, and not the ureteric-bud derived population.

### The novel mutant-specific cluster is of cortical and medullary stroma identity

To further analyze the identity of the novel *Ptch1*-KO-specific cluster, we isolated and re-clustered the entire stromal population from our dataset. We identified 7 stromal clusters including medullary, marked by *Pgfrb* and *Tenascin-C*, cortical marked by *Foxd1* and *Aldh1a2*, collecting duct marked by *Penk*, and ureteric stroma marked by *Dlk1* expression (**Figure 4A-D**). Interestingly, the *Ptch1*-KO contained a distinct stromal population that is of cortical and medullary identity (**Figure 4A**). While *tdTomato* was ubiquitously expressed in the stromal population (**Figure 4E**), the mutant-specific cortical/medullary stroma cluster exhibited elevated *tdTomato* confirming our data showing that these cells are derived from the *Osr1*+ metanephric progenitors (**Figure 4E**).

**Figure 4:**
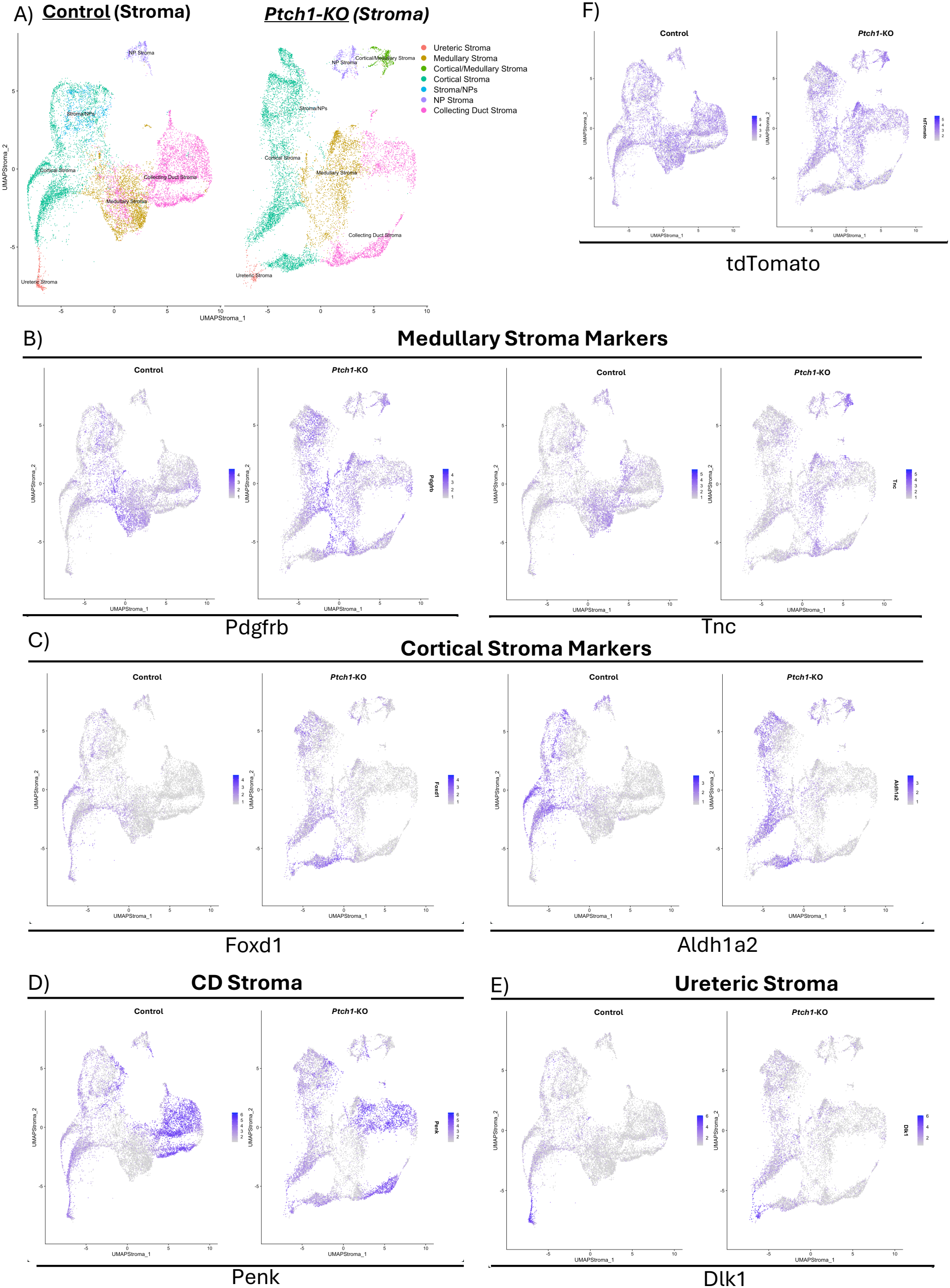
The novel mutant-specific stromal cluster is of cortical and medullary identity. A) To uncover the identity of the novel mutant-specific stromal cluster, the overall stromal population was extracted and re-clustered. UMAP visualization highlights the novel-mutant specific stromal cluster which has a cortical/medullary identity. B, C, D, E) Representative genes used to identify the medullary, cortical, collecting duct, and ureteric stroma. F) The novel mutant-specific cortical/medullary stromal cluster exhibits tdTomato expression.

To investigate the transcriptomic profile of the mutant-specific cortical/medullary stroma cluster, we identified the top upregulated genes in this population using the Feature Plot function (**Figure 5A, Supplementary Figure S1**). The majority of the genes identified exhibit specific expression to the mutant-specific cluster but their expression is only elevated in very few cells within the cluster (**Supplementary Figure S1**). *FoxF1* and *FoxF2* are present in the top upregulated genes, consistent with our bulk RNA-seq dataset. Remarkably, both *FoxF1* and *FoxF2* exhibit specific and elevated expression in the mutant-specific cortical/medullary stroma marker (**Figure 5B,C**).

**Figure 5:**
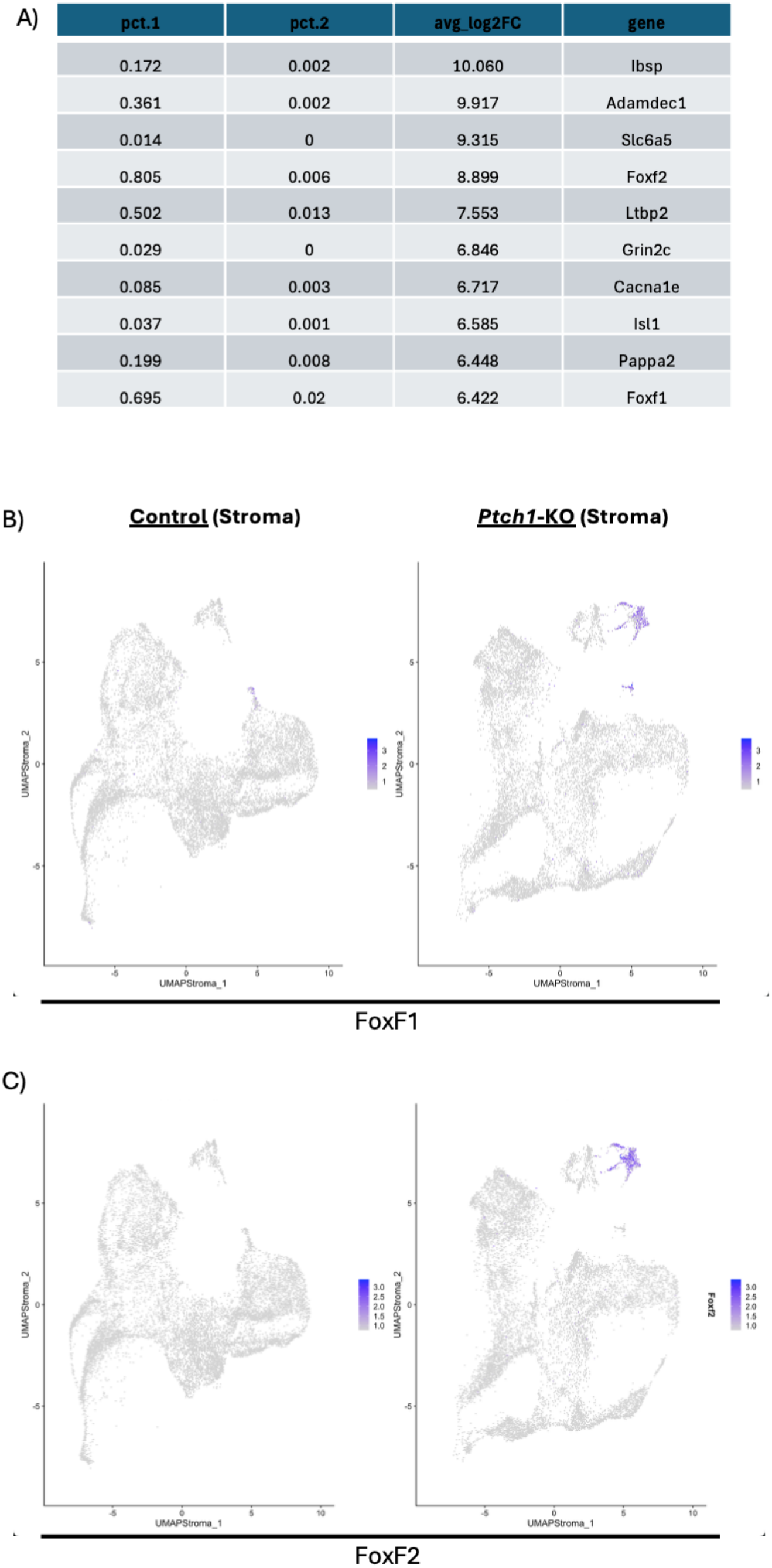
The novel mutant-specific stromal cluster exhibits elevated and unique expression of *FoxF1* and *FoxF2*. A) Top 10 upregulated genes expressed by the novel mutant-specific cluster. B) The mutant-specific stromal cluster exhibits significant and specific expression of *FoxF1* and *FoxF2*.

### Genetic inactivation of FoxF1 or FoxF2 in the *Ptch1*-KO background rescues UPJO and hydronephrosis

Next, we aimed to determine the functional contribution of *FoxF1* and *FoxF2* in UPJO pathogenesis. We generated mice with genetic inactivation of both *Ptch1* and *FoxF1* or with both *Ptch1* and *FoxF2* targeted to the *Osr1*+ metanephric mesenchyme [*Ptch1*;*FoxF1*-KO; *Osr1Cre;Ptch1^loxP/-^;FoxF1^loxP/-^*); (*Ptch1;FoxF2*-KO; *Osr1Cre;Ptch1^loxP/-^;FoxF2^loxP/-^*) mice]. Using E18.5 kidneys from control, *Ptch1*-KO, *Ptch1*;*FoxF1*-KO, and *Ptch1*;*FoxF2*-KO mice, we microdissected a region containing the UPJ, utilized the Urea-Based Amino-Sugar method of tissue clearing, conducted immunofluorescence for Raldh2 which marks ectopic stromal cells, performed Lightsheet microscopy, and generated 3-D images. Consistent with the known expression of *Raldh2*, the UPJ of control kidneys did not contain ectopically localized Raldh2*+* stromal cells but did express Raldh2 in the kidney cortex as expected (**Figure 6A,A’,A’’; Supplementary Movie S1**). In contrast, Raldh2*+* stromal cells were identified as ectopically localized to and obstructing the UPJ of *Ptch1*-KO kidneys (**Figure 6B,B’,B’’; Supplementary Movie S2**). Remarkably, *Ptch1;FoxF1*-KO and *Ptch1;FoxF2*-KO kidneys did not exhibit UPJO and hydronephrosis, were not obstructed by ectopic Raldh2*+* stromal cells, but demonstrated normal expression of Raldh2 in the cortex (**Figure 6C-D’’; Supplementary Movie S3, S4**).

**Figure 6:**
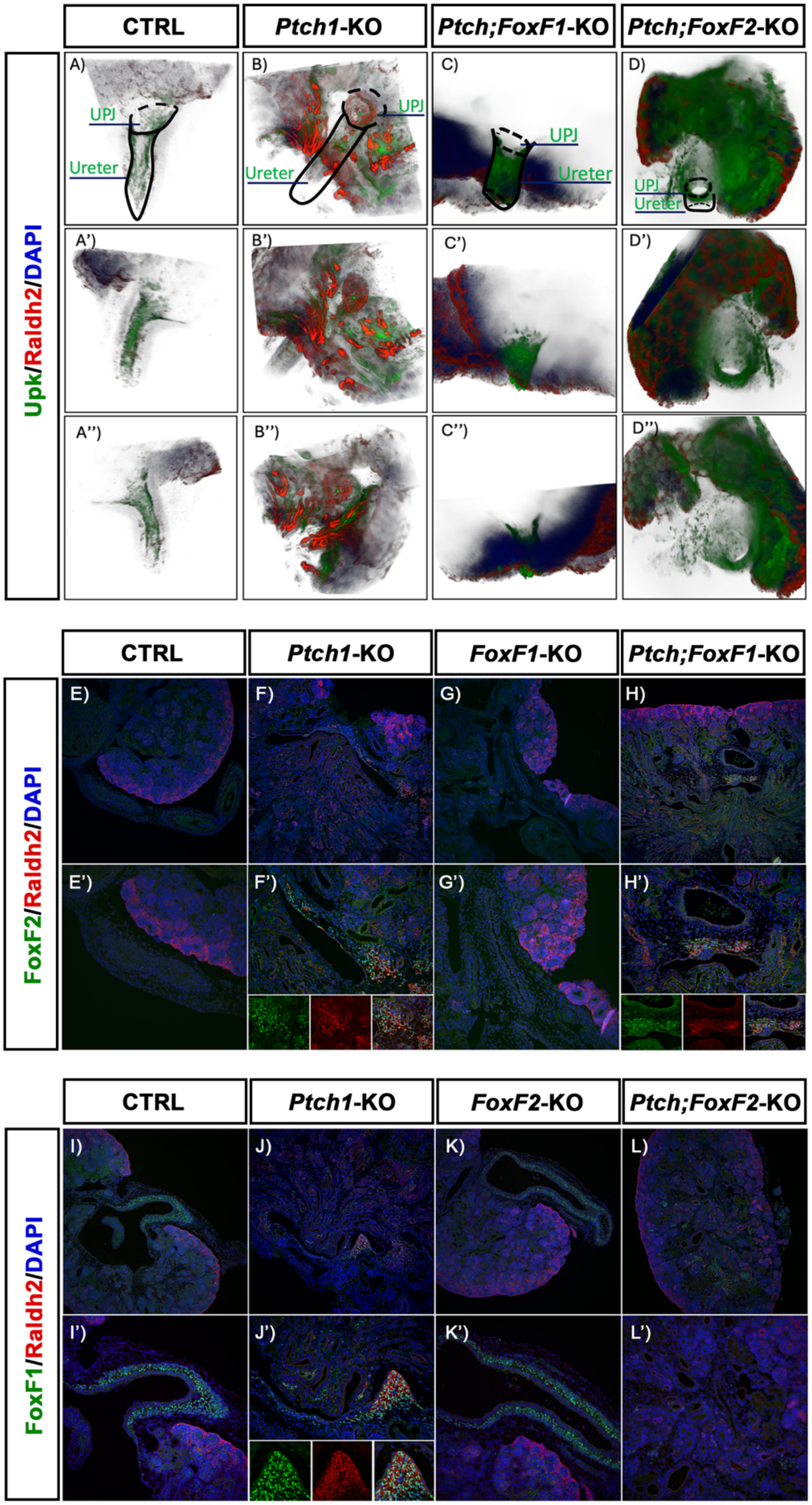
Genetic inactivation of FoxF1 or FoxF2 prevents obstruction of the UPJ by ectopic Raldh2+ stromal cells in Ptch1-KO kidneys. A,A’,A”) Urea-Based Amino-Sugar Mixture (UBAS) method of tissue clearing and subsequent light-sheet fluorescence microscopy of control UPJ show cortical expression of Raldh2 (red) and uroplakin (*upk*) (green) expression along the ureter. Control UPJ do not contain ectopic Raldh2+ stromal cells (n = 6). B, B’, B”) 3D reconstruction established that E18.5 *Ptch1*-KO UPJ are obstructed by ectopically localized Raldh2+ stromal cells (n = 4). C-D”) *Ptch1;FoxF1*-KO and *Ptch1;FoxF2*-KO UPJ are not obstructed by Raldh2+ stromal cells (n = 3). E–L’) Immunofluorescence staining of E18.5 kidney sections for FoxF2/Raldh2 (E–H’) and FoxF1/Raldh2 (I–L’). Lower panels show higher magnification views of the UPJ region. E, E’) FoxF2 is not expressed in control kidney or ureter; Raldh2 is restricted to the renal cortex. F, F’) FoxF2 is expressed *de novo* in *Ptch1-*KO mutant kidneys and co-localizes with ectopic Raldh2+ stromal cells at the UPJ. G, G’) FoxF2 remains undetectable in FoxF1-KO kidneys. H, H’) In *Ptch1;FoxF1-*KO mutant kidneys, *de novo* FoxF2 expression is reduced in residual Raldh2+ cells in the pelvic mesenchyme, which are not localized to the ureter. I, I’) FoxF1 is expressed in the ureteric mesenchyme of control kidneys but not within the kidney. J, J’) FoxF1 is expressed *de novo* in *Ptch1-*KO mutant kidneys and co-localizes with ectopic Raldh2+ stromal cells at the UPJ. K, K’) FoxF1 expression in the ureteric mesenchyme is preserved in FoxF2-KO kidneys. L, L’) Ectopic FoxF1+/Raldh2+ cells are not detected in *Ptch1;FoxF2-*KO mutant kidneys. Insets in F’, H’ and J’ show single-channel and merged images of the boxed region. FoxF1 and FoxF2 (green), Raldh2 (Red) and DAPI (blue) marks nuclei. n =3 for each tissue.

To investigate mechanisms whereby deficiency of *FoxF1* or *FoxF2* in *Ptch1-*KO mice could regulate the location of Raldh2*+* cells, we hypothesized that FoxF1 or FoxF2 might regulate the expression of the other such that deficiency of either would eliminate FoxF expression in Raldh2+ cells and mitigate their ectopic location in the UPJ. Analysis of FoxF1 or FoxF2 expression in compound mutant kidney tissue sections (FoxF2/Raldh2: Figure 6E–H’; FoxF1/Raldh2: Figure 6I–L’). In *Ptch1;FoxF1-*KO mutant kidneys, de novo FoxF2 expression was retained in a residual population of Raldh2+ cells within the pelvic mesenchyme, but these cells were not localized to the ureter, consistent with the absence of UPJO and hydronephrosis in these mice (Figure 6H,H’; Figure 6C–C’’). Deficiency of *FoxF2*, alone, did not interfere with FoxF1 expression in the ureter (Figure 6K’). In *Ptch1;FoxF2-*KO mutant kidneys, neither FoxF1+ nor Raldh2+ cells were observed in the region of the UPJ (Figure 6L,L’). Together, these results indicate that neither FoxF1 or FoxF2 controls the expression of the other. Our data further indicate that deficiency of either FoxF1 or FoxF2 in the context of *Ptch1* deficiency abrogates ectopic location of Raldh2+ cells at the UPJ, suggesting that expression of both of these FoxF family members is required to generate the full obstructive phenotype due to ectopic Raldh2+ stromal cell localization to the UPJ.

## Discussion

Hh signaling acts in a cell-lineage-specific manner during murine kidney morphogenesis. Loss-of-function genetic mouse models demonstrate a functional requirement for Hh signaling in the establishment of the number of nephrons formed, genesis of the cortical stroma, and regulation of the pacemaker functions that accompany contraction of the ureter and pelvis.^22,45–47^ Loss of Hh signaling in these developmental contexts acts by increasing the level of GLI3 repressor relative to the level of GLI3 activator.^48,49^ The developing mammalian kidney is also sensitive to the dose of Hh signal; constitutive active Hh signaling causes obstructive hydronephrosis due to UPJO.^22^

Congenital UPJO due to intrinsic narrowing of the ureter at the pelvic-ureteric junction is the most frequent form of human congenital obstructive hydronephrosis.^13–16^ The pathologic phenotype of UPJO, namely narrowing of the ureter at the UPJ, smooth muscle hypertrophy and infiltration of the constricted and obstructing ureteric segment by interstitial cells, is understood; yet, the underlying pathogenic mechanisms remain poorly defined. Discovery of UPJO pathogenesis has been limited by lack of mouse models for UPJO and lack of molecular analysis of the affected tissue in humans. We previously demonstrated that genetic inactivation of *Ptch1* in *Osr1+* metanephric mesenchyme progenitor cells causes UPJO. *Ptch1-*deficiency-mediated constitutive activation of Hh signaling led to ectopic localization of embryonic Raldh2*+* stromal cells to the UPJ. Analysis of obstructive ureteric tissue from pediatric patients undergoing UPJ reconstruction to correct UPJO demonstrated increased expression of stromal and Hh-signaling genes further complementing our findings in the mice.^22^ These findings provide a foundation to identify molecular effectors that act downstream of Hh signaling during the genesis of UPJO. Here, we elucidated molecular mechanisms activated by increased levels of Hh-GLI signaling and which are required for development of congenital UPJO and hydronephrosis. Bulk RNA-seq and scRNA-seq of mutant kidney tissues revealed that *FoxF1* and *FoxF2* are upregulated by constitutively active Hh signaling in mice with UPJO. Immunofluorescence analysis confirmed abnormal expression of FoxF1 and FoxF2 in *Ptch1*-KO kidneys and co-expression with a novel cluster of obstructing Raldh2*+* stromal cells. Genetic deficiency of *FoxF1* or *FoxF2* in mice with deletion of *Ptch1* results in rescue of UPJO and hydronephrosis with demonstrated absence of obstructive stromal cells. Analysis of FoxF1 and FoxF2 expression in situ revealed that they are not interdependent. Deficiency of either in the context of *Ptch1* deficiency abrogates ectopic localization of Raldh2+ cells to the UPJ. Together, these findings support a proposed model of UPJO pathogenesis. Our models posits that *Ptch1* inactivation targeted to the *Osr1*+ metanephric mesenchyme upregulates *FoxF1* and *FoxF2* in a subset of *Foxd1+/Raldh2+* cortical/medullary stromal cells which causes these cells to abnormally localize to and subsequently obstruct the UPJ, thereby causing UPJO and hydronephrosis (**Figure 7**). Our model predicts that *FoxF1/2* genes act to control stromal cell migration to the UPJ by mechanisms that remain to be elucidated.

**Figure 7:**
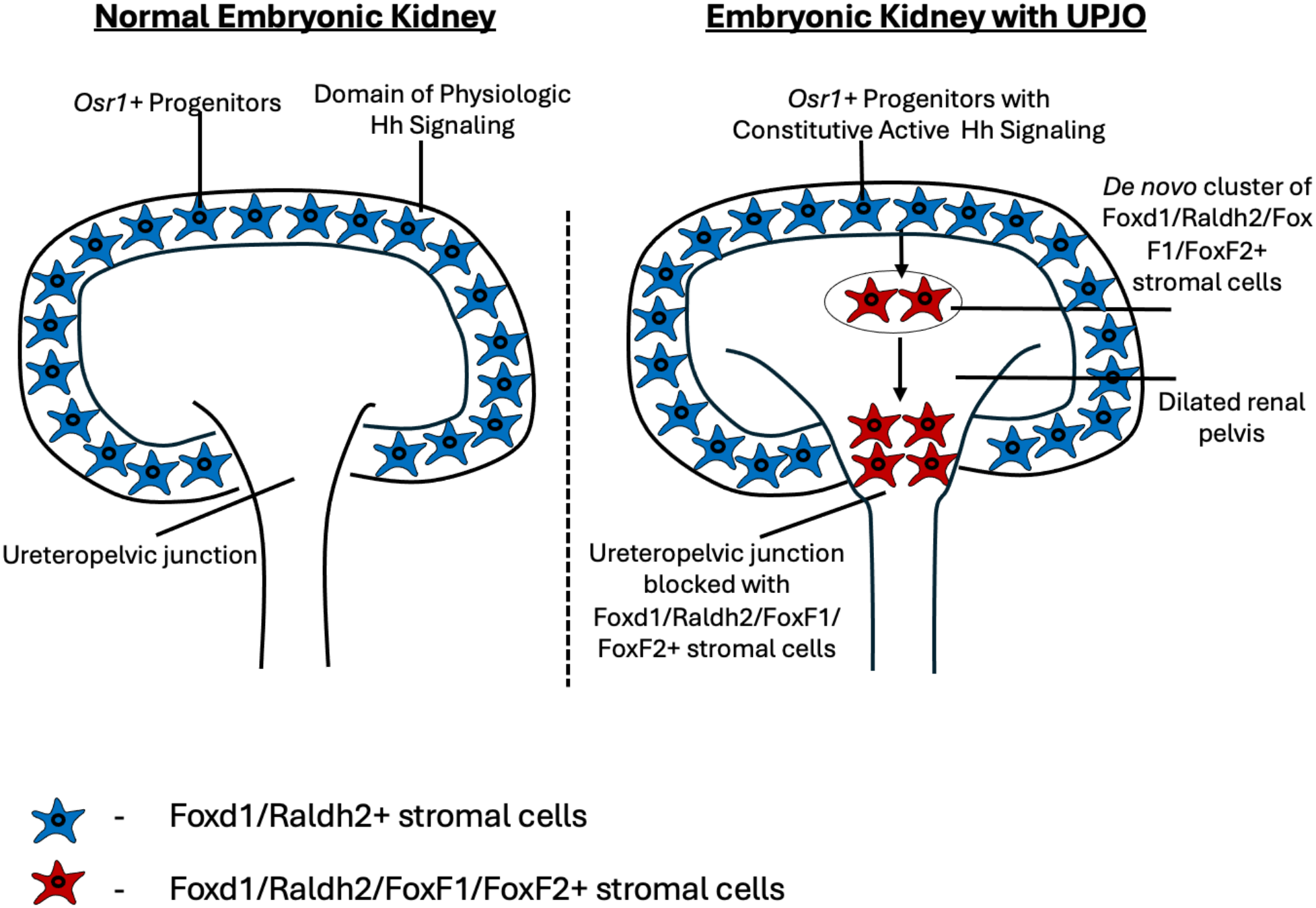
Mechanistic model of UPJO. Constitutively active Hh signaling in Osr1+ metanephric progenitors causes UPJO and hydronephrosis by causing upregulation of FoxF1 and FoxF2 in a subset of Foxd1/Raldh2+ cortical stromal cells resulting in ectopic localization and subsequent obstruction of the UPJ.

Genetic variants which have been linked to UPJO in humans include *TBX18*, *BMP4*, and *GEN1*.^50–54^ While these rare gene variants are associated with UPJO, their role in pathogenic pathways that generate congenital UPJO have yet to be demonstrated. Genetic mouse models that provide insight into UPJO pathogenesis are similarly limited and distinct from that in mice reported here. Genetic inactivation of *Sec10*, a component of a protein complex responsible for targeting of exocytic vesicles to the plasma membrane in urothelial cells results in bilateral UPJO.^55–58^ In these mice, UPJO arises from an overgrowth of SMA+ cells that occlude the UPJ, apoptosis of urothelial cells, loss of uroplakin expression, and induction of tissue fibrosis.^57,58^ In contrast, *Ptch1-*KO mice with UPJO, described here, exhibit an intact urothelium and sustained expression of uroplakin along the ureter. Further, scRNA-seq data showed that the novel mutant specific stromal cluster does not exhibit increased expression of fibrotic markers.

UPJO and severe hydronephrosis is also observed in mice with genetic inactivation of *Smad4*, a common mediator of Transforming Growth Factor Beta family (TGFß) signaling. The UPJO described in *Smad4-*deficient mice has been argued to be a consequence of a reduction in the number of contractile ureteral smooth muscle cells.^59^ In contrast, we did not observe changes in SMA expression nor histologic appearance of the ureter in our *Ptc1-KO* mice.

Despite compelling experimental evidence establishing the role of Hh-FoxF1/2 in murine UPJO pathogenesis, clinical evidence in humans remains to be generated. Human patients with inactivating (loss-of-function generating) mutations of FOXF1 exhibit a range of kidney malformations including hydronephrosis, hydroureter, obstructive renal dysplasia, vesicoureteral reflux, multicystic kidneys, and renal hypoplasia.^60,61^ These pathologic phenotypes are explained, in part, by the expression of FOXF1 in the ureter and the general observation that hydronephrosis can be associated with damage to ipsilateral kidney tissue. Yet, UPJO is not associated with *FoxF1-*deficiency in humans, an observation that is consistent with our findings that *FoxF1* is upregulated in *Ptch1-KO* mice, a gain-of-function versus a loss-of-function. Humans exhibiting upregulation or overexpression of FOXF1 have yet to be reported. In contrast, to *FOXF1, FOXF2* variants are not known to play a role in human kidney malformation.

Our results provide a basis for clinical investigation in human congenital intrinsic UPJO. The novel expression of *FoxF1* and *FoxF2* in Raldh2*+* stromal cells provide a basis to investigate the utility of *FoxF* members as specific biomarkers. As in our previous work, tissue specimens obtained at the time of UPJO repair can be studied to detect the presence of FOXF1 and FOXF2 expression. Our findings can also serve as a basis to study the presence of Hh effectors and FoxF genes in urine of patients with or without UPJO. Further evidence of a *Hh-FoxF* pathogenic pathway in human UPJO would provide a foundation to explore the utility of targeting Hh signaling and FoxF gene expression in patients with incomplete UPJO and evidence of disease progression with a goal to arrest the worsening of this disorder and abrogate a need for corrective surgery.

## Supporting information

Lacanlale, Qubisi,Rosenblum; Supplemental Movie 1

Lacanlale, Qubisi,Rosenblum; Supplemental Movie 2

Lacanlale, Qubisi,Rosenblum; Supplemental Movie 3

Lacanlale, Qubisi,Rosenblum; Supplemental Movie 4

## Acknowledgements

We thank the staff at The Centre for Phenogenomics core for all histology work, the Princess Margaret Genomics Centre (PMGC) for all scRNA-seq analysis, and The Center for Applied Genomics (TCAG) for all RNA-seq analysis. This work was supported by the Canadian Institute for Health Research and a Tier I Canada Research Chair to NDR.

## Author contributions statement

JL, SQ, and NDR were responsible for designing research studies, conducting experiments, acquiring data, analysing data, and writing the manuscript. All authors approved the final version of the manuscript.

---

**Supplementary Figure S1:**
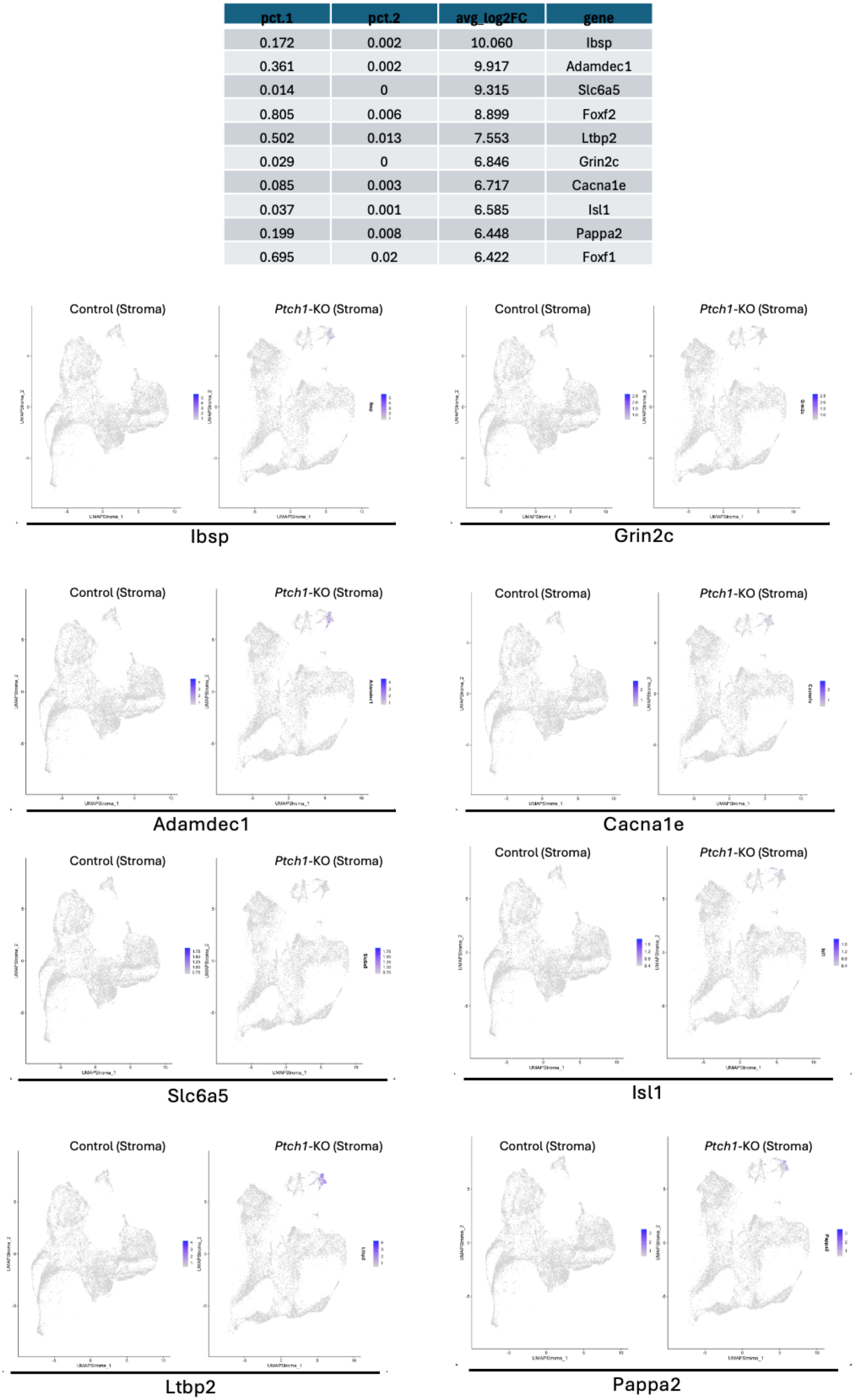
Visualization of all top 10 upregulated genes in the mutant-specific stromal cluster. FeaturePlot was used to determine the expression pattern of each of the top 10 upregulated genes identified in the mutant specific cortical/medullary stroma cluster.

**Supplementary Movie S1:**
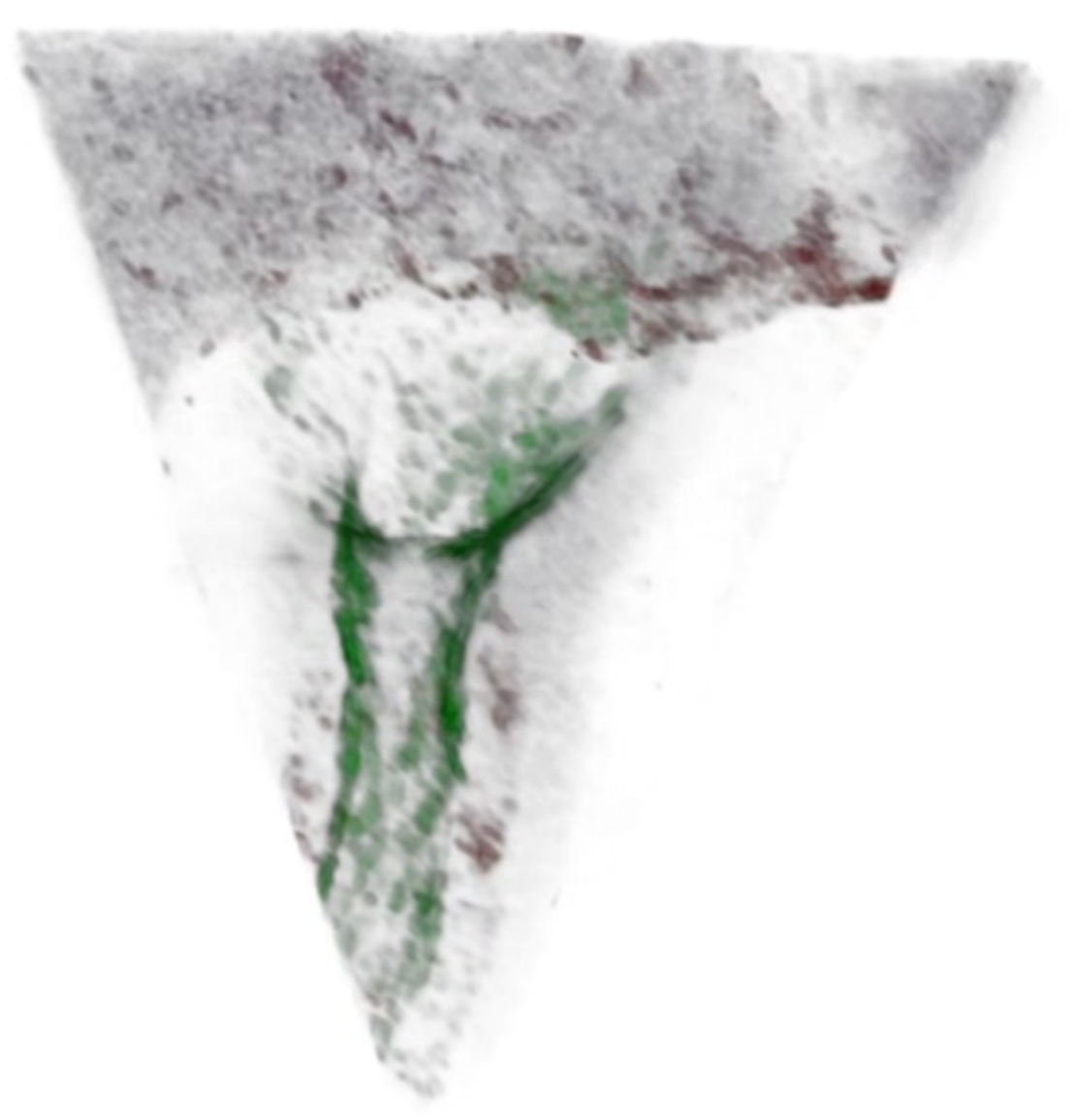
3D reconstruction of control ureteropelvic junction. Lightsheet fluorescence microscopy and tissue clearing was conducted on a microdissected region of control (*Ptch1^loxP/+^*) kidneys containing the UPJ. Uroplakin (green) marks the ureteric epithelium and Raldh2 (red) marks cortical stromal cells.

**Supplementary Movie S2:**
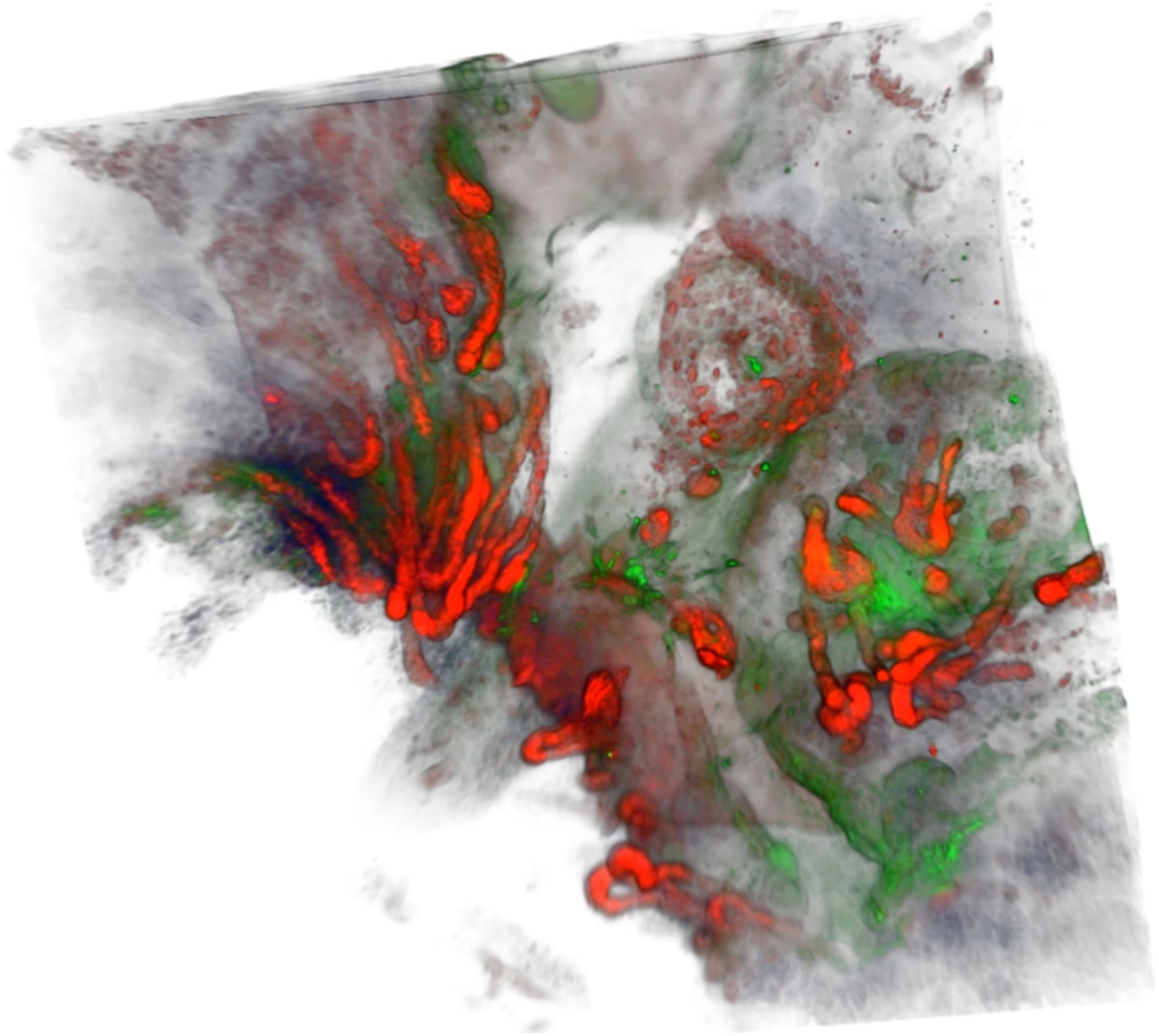
3D reconstruction of *Ptch1*-KO ureteropelvic junction. Lightsheet fluorescence microscopy and tissue clearing was conducted on a microdissected region of *Ptch1*-KO (Osr1Cre;*Ptch1^loxP/-^*) kidneys containing the UPJ. Uroplakin (green) marks the ureteric epithelium and Raldh2 (red) marks cortical stromal cells as well as ectopic and obstructive stromal cells.

**Supplementary Movie S3:**
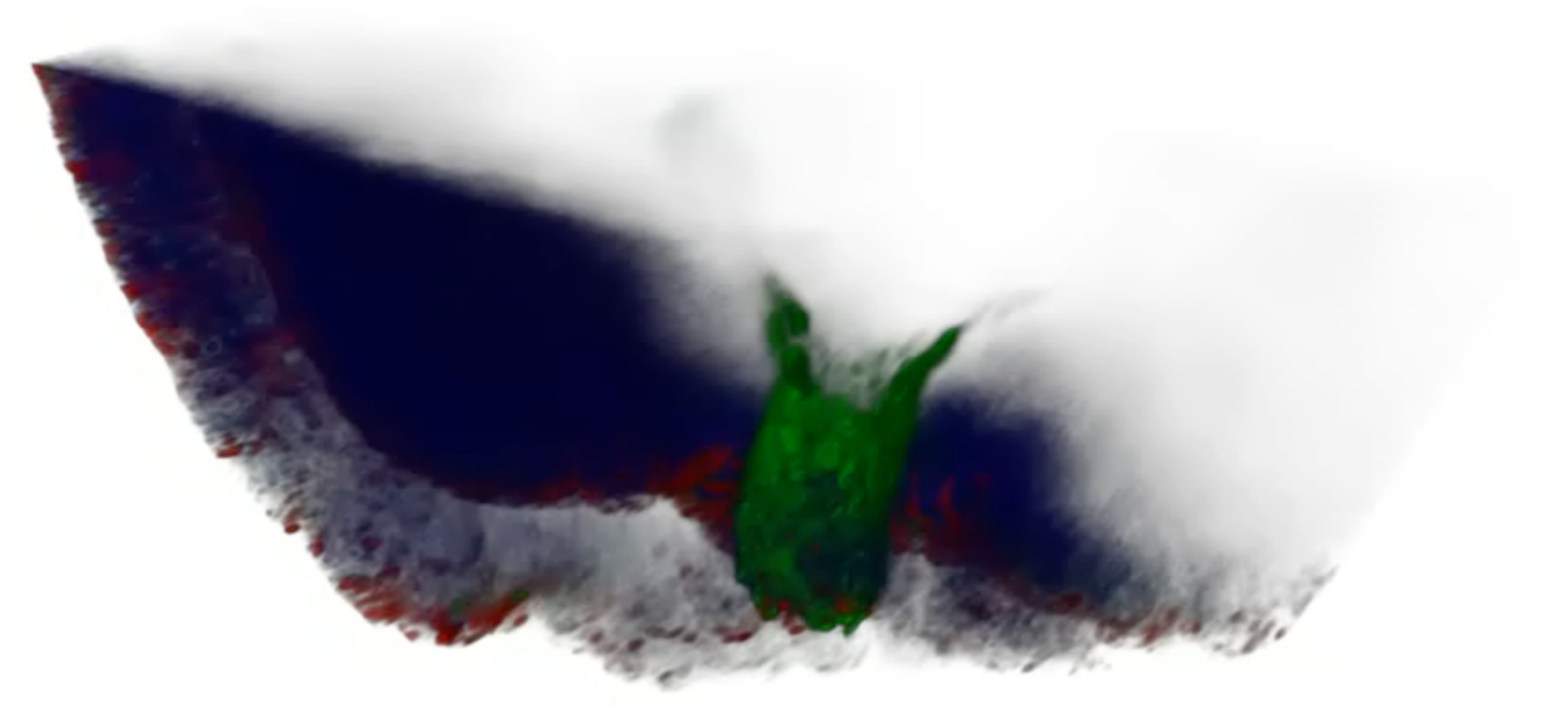
3D reconstruction of *Ptch1;FoxF1*-KO ureteropelvic junction. Lightsheet fluorescence microscopy and tissue clearing was conducted on a microdissected region of *Ptch1;FoxF1*-KO (Osr1Cre;*Ptch1^loxP^/-;FoxF1^loxP/-^*) kidneys containing the UPJ. Uroplakin (green) marks the ureteric epithelium and Raldh2 (red) marks cortical stromal cells. Obstructive Raldh2+ stromal cells are absent in *Ptch1;FoxF1*-KO UPJ.

**Supplementary Movie S4:**
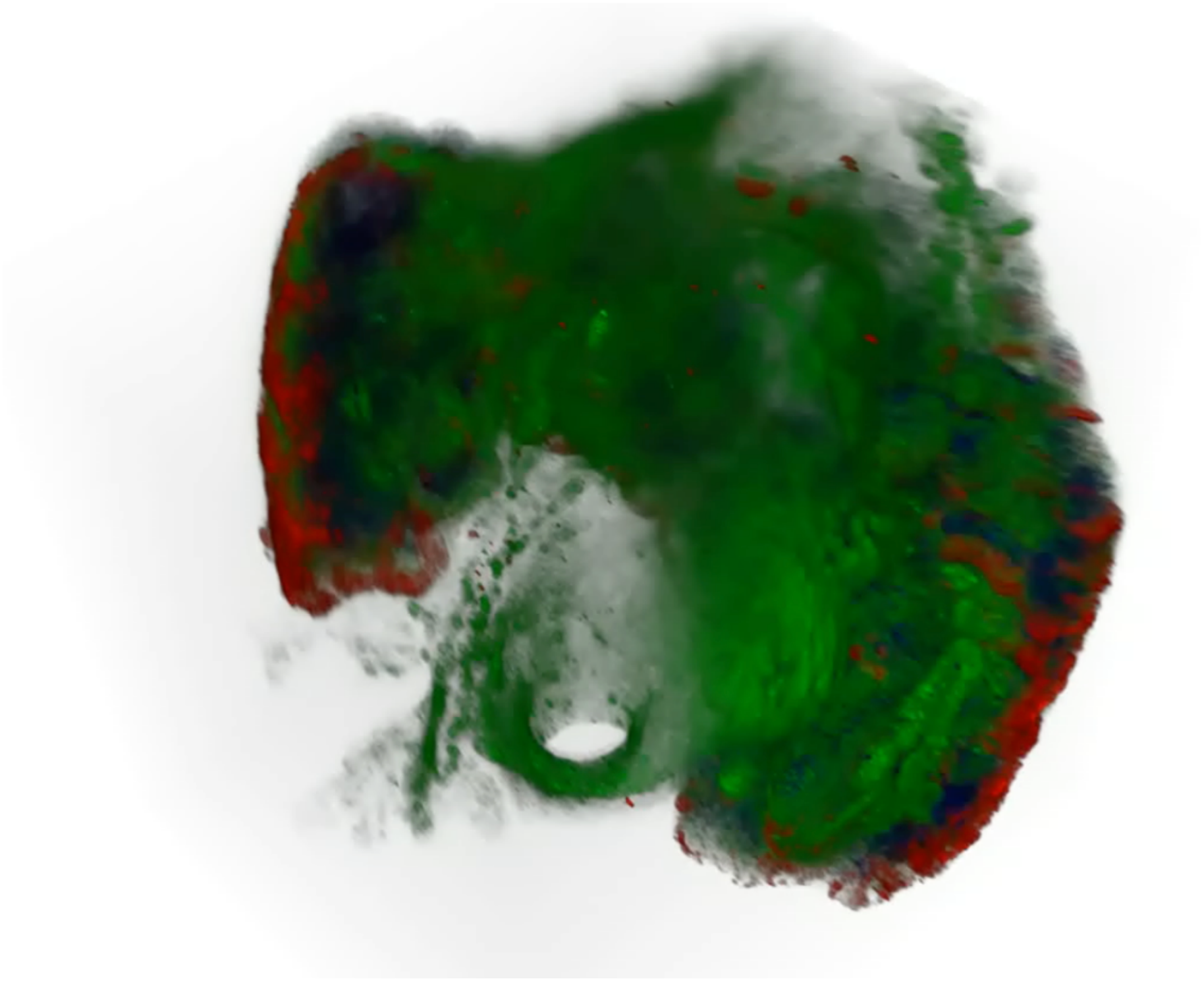
3D reconstruction of *Ptch1;FoxF2*-KO ureteropelvic junction. Lightsheet fluorescence microscopy and tissue clearing was conducted on a microdissected region of *Ptch1;FoxF2*-KO (Osr1Cre;*Ptch1^loxP^/-;FoxF2^loxP/-^*) kidneys containing the UPJ. Uroplakin (green) marks the ureteric epithelium and Raldh2 (red) marks cortical stromal cells. Obstructive Raldh2+ stromal cells are absent in *Ptch1;FoxF2*-KO UPJ.

